# Charting single-nucleus chromatin accessibility in human pancreatic islets

**DOI:** 10.64898/2026.12.15.774143

**Authors:** Jonas Lemvig, Isabell Victoria Strandby Ernst, Jesper Grud Skat Madsen

## Abstract

**Aims/hypothesis:** The cis-regulatory landscape of human islets remains incompletely characterised. We aimed to construct an integrated chromatin accessibility atlas of human islets and to identify cell type-specific regulatory programmes associated with type 2 diabetes and other donor-level phenotypes.

**Methods:** We reprocessed and integrated public single-nucleus ATAC-seq data from eight studies identifying cell types and cycling cells. Cycling cell proportions were modelled with binomial generalised linear mixed models. A semi-supervised variational autoencoder learned both cell and donor embeddings, and donor embeddings were tested for association with chromatin accessibility and donor-level phenotypes. Associated peaks were linked to target genes using the activity-by-contact model and tested for enrichment of GWAS variants. Candidate transcription factors were prioritised by motif enrichment, motif ablation using ChromBPNet models and gene expression, and were assessed in an independent islet proteomic dataset.

**Results:** The atlas comprises 526,082 nuclei from 98 donors and resolves 15 cell populations, including rare epsilon cells (n=317 nuclei) and Schwann cells (n=282 nuclei). Cycling cells (22,529 nuclei, 4.3%) followed trajectories towards all four major endocrine cell types, and their proportions were associated with age, BMI, sex and type 2 diabetes. The five donor components associated with type 2 diabetes were linked to 58,976 peaks in alpha cells and 50,464 in beta cells; these peaks were largely cell type-specific and enriched for GWAS variants for diabetes- and glucose-related traits. PBX1 emerged as a candidate regulator of beta cells in type 2 diabetes, supported by motif enrichment, model-based motif importance, elevated expression and GWAS enrichment of its predicted target peaks. In an independent proteomic dataset, PBX1 protein abundance was higher in type 2 diabetic than in non-diabetic donors (adjusted p=0.014), was positively associated with HbA_1c_ (β=1.55, adjusted p=0.003) and was negatively associated with glucose-stimulated insulin secretion (β=-0.16, adjusted p=0.032).

**Conclusions/interpretation:** This atlas provides a reusable reference for regulatory variation across common and rare human islet cell types and a framework for linking chromatin accessibility to donor phenotypes. It nominated *PBX1* as a candidate regulator of beta cell dysfunction in type 2 diabetes. The atlas can be browsed at https://www.isletcartography.com/.

## Introduction

Pancreatic islets of Langerhans consist of multiple endocrine cell types (alpha, beta, delta, pancreatic polypeptide (PP), and epsilon cells), which in unison coordinate systemic glucose homeostasis by coupling nutrient sensing to hormone secretion. Increasing evidence suggests that islet cells are heterogeneous. Distinct subtypes of alpha and beta cells have been observed at the epigenetic[1], transcriptomic[2], and functional[3, 4] levels, suggesting that endocrine cells can occupy multiple regulatory and functional states. The proportions of these states can shift across physiological and pathological contexts, including type 2 diabetes, where islet cells fail to appropriately secrete hormones in response to nutrient stimuli. Despite growing recognition of this heterogeneity, the regulatory mechanisms that define islet cell states and govern their variation across cell types and individuals remain incompletely understood. These mechanisms are encoded, in part, by cell type-specific cis-regulatory programs that can be profiled at scale with single-nucleus ATAC-seq (snATAC-seq), enabling the systematic mapping of regulatory states across endocrine and non-endocrine compartments.

Several groups and consortia have generated maps of human islet chromatin accessibility from diverse non-diabetic, prediabetic, and type 2 diabetic donors using snATAC-seq[1, 5–11]. However, individual studies are typically limited by modest sample size, restricting statistical power and the ability to detect robust regulatory signals. Integrating data across studies offers a path towards increased statistical power and reproducibility, but cross-study integration remains challenging. For example, it has previously been observed that naively overlapping differentially expressed genes across single-cell RNA-sequencing studies in islets of Langerhans yields poor recall, underscoring the difficulty of identifying reproducible signals across studies[12]. These challenges likely arise from technical variability across studies, including differences in library preparation protocols, sequencing depth, filtering strategies, and metadata completeness, which can lead to obfuscation of true biological effects or generate spurious associations. Such issues are expected to be even more pronounced across snATAC-seq studies, where the data is inherently sparse and often lacks fully overlapping feature sets across studies.

## Methods

### Datasets

Augsornworawat[5]: Raw snATAC-seq sequencing reads were obtained from the NCBI Gene Expression Omnibus under accession GSE199636, and only samples derived from untreated human purified islets were included in the analysis. Donor-level metadata were obtained from the corresponding supplementary files.

Chiou[11]: Raw snATAC-seq sequencing reads were obtained from the NCBI Gene Expression Omnibus under accession GSE160472 and GSE163160, and only samples derived from untreated human purified islets were included in the analysis. Combinatorial barcode libraries were reconstructed according to the indexing specifications described in the original study and its referenced protocol. Sample- and donor-level metadata were obtained from the corresponding supplementary files.

HPAP[10]: Raw snATAC-seq sequencing reads were obtained from the Human Pancreas Analysis Program (HPAP) via the PANC-DB data portal. Only samples derived from primary human pancreatic islets were included. Donors younger than 18 years of age were excluded from the analysis. Sample- and donor-level metadata, including clinical and demographic variables, were obtained from the corresponding HPAP metadata releases.

Thibodeau[8]: Raw snATAC-seq sequencing reads were obtained from the NCBI Gene Expression Omnibus under accession GSE165212, and only samples derived from untreated human purified islets were included in the analysis. Donor-level metadata were obtained from the corresponding GEO records.

Benaglio[6]: Raw snATAC-seq sequencing reads were obtained from the NCBI Gene Expression Omnibus under accession GSE205853, and only samples derived from untreated human purified islets were included in the analysis. Sample- and donor-level metadata were obtained from the corresponding supplementary files.

Wang[1]: Raw snATAC-seq sequencing reads were obtained from the NCBI Gene Expression Omnibus under accession GSE169453, and only samples derived from untreated human purified islets were included in the analysis. In addition, raw single-nucleus multiome data were obtained from GEO under accession GSE200044; the single-nucleus ATAC-seq modality was included in the integrated atlas, while the single-nucleus RNA-seq modality was used for comparative analyses. Sample- and donor-level metadata were obtained from the corresponding supplementary files.

Rai[7]: Raw snATAC-seq data were obtained from the Finland-United States Investigation of NIDDM Genetics (FUSION) Study through the database of Genotypes and Phenotypes (dbGaP; accession phs001188.v3.p1). Only samples derived from purified human pancreatic islets were included in the analysis. Donor-level metadata were obtained from the corresponding FUSION metadata releases.

Weng[9]: Raw snATAC-seq sequencing reads were obtained from the NCBI Gene Expression Omnibus under accession GSE195523, and only samples derived from untreated human purified islets were included in the analysis. Sample- and donor-level metadata were obtained from the corresponding supplementary files. The recovered cell barcodes could not be matched to any available whitelist and appeared to have been pre-filtered in the deposited data.

### Metadata harmonization

The original study metadata were combined and mapped to a unified schema (ESM Table 1). For each field, we retained the original value (as reported by the study) and a harmonised value used for cross-study analyses. When needed, units and encodings were standardised (e.g., age in years; BMI in kg/m²; HbA_1c_ in mmol/mol). For ethnicity, original ethnicity labels were retained and harmonised to the minimum categories Latino, African American, and white, with missing values labelled Unknown. Labels containing “Caucasian” were recorded as white in accordance with current biomedical style guidance[14]. Race and ethnicity were treated as social (not biological) constructs and interpreted in that context. For sex, original donor sex labels were retained and validated using *XIST* gene activity (gene score) and the ratio of fragments aligning to chromosome X relative to autosomes (X:A ratio).

### snATAC-seq alignment and fragment generation

snATAC-seq reads were aligned to the human reference genome GRCh38 (hg38) using STAR[15] (v2.7.10b) with STARsolo for barcode handling. Spliced alignment was disabled for ATAC-seq (by constraining intron length and effectively disabling splice junction usage), and only uniquely mapping reads were retained. Alignments were output as coordinate-sorted BAM files and indexed with SAMtools[16] (v1.17). Fragment files were generated from BAMs using sinto, then sorted, bgzipped, and indexed with tabix[17] (htslib v1.21).

### snATAC-seq quality control

Per-nucleus QC metrics were computed in ArchR[18] (v1.0.3) using the fragment files, including unique fragments per cell (log10(nFrags)), TSS enrichment, nucleosome ratio, and blacklist ratio (fraction of fragments overlapping ENCODE blacklist regions[19]). We generated per-sample QC plots (TSS enrichment versus log10(nFrags), blacklist ratio, and nucleosome ratio) and applied sample-specific filtering thresholds to remove low-quality nuclei while accounting for differences in sequencing depth and background across studies. Cells were retained if they exceeded the sample-specific minimum fragment threshold, had TSS enrichment within the specified range, and had blacklist and nucleosome ratios below the specified maxima (ESM Table 2). After peak calling, we computed the fraction of fragments in peaks (FRiP) as an additional QC metric.

### Integration and clustering

After QC filtering, cells were embedded using iterative LSI in ArchR on the TileMatrix (50,000 variable features; dims 1 to 50; 4 iterations), followed by Harmony[20] batch correction using sample and study as the integration variables (dims 2 to 50; epsilon=1e−4). We chose study as it is strongly associated with batch effects, and sample because it is the experimental unit. Cells were clustered on the Harmony embedding at low resolution (resolution=0.2) to define groups for downstream pseudobulk analyses and at high resolution (resolution=20) to support the identification of doublet-enriched clusters. Harmony integration performance was evaluated using rescaled graph LISI (iLISI for batch mixing and cLISI for biological separation) computed from kNN graphs and rescaled to the range 0 to 1[20, 21].

### Peak calling and peak-based re-embedding

Cluster-level pseudobulk coverages were computed in ArchR, and peaks were called per cluster using MACS2[22] via ArchR’s reproducible peak set workflow (default MACS2 settings). A PeakMatrix was constructed and used to recompute LSI, Harmony integration, and clustering using peak-derived features. Peak calling and peak-based re-embedding were repeated after QC filtering and again after doublet/cluster removal to update the peak set on the retained cells.

### Doublet detection and iterative removal

Putative doublets were identified using ArchR doublet scores (TileMatrix; dims 1 to 50; nTrials=10; filterRatio=1), AMULET (q<0.05), and scDblFinder (PeakMatrix clusters). For scDblFinder, doublet calling was run 10 times per sample (aggregateFeatures=TRUE; nfeatures=25; processing=“normFeatures”; dbr.sd=1), and cells called as doublets in ≥9/10 runs were flagged. Doublet burden was evaluated at high-resolution clusters, which were removed if (i) all three methods flagged ≥20% of cells within the cluster or (ii) any single method flagged ≥70% of cells; in a later iteration, the single-method threshold was relaxed to ≥40% and combined with cluster-level QC outlier patterns (e.g., FRiP, blacklist ratio, nucleosome ratio). After removal, peak calling, embedding, and clustering were repeated.

### Cell type annotation and UMAP embedding

After QC, integration, and doublet removal, high-resolution clusters were annotated using accessibility-derived gene activity scores from the ArchR GeneScoreMatrix (no imputation). Marker features were identified with getMarkerFeatures (Wilcoxon test; bias correction for TSSEnrichment and log10(nFrags)) and filtered using FDR ≤ 0.01 and Log2FC ≥ 1.25. High-resolution clusters with concordant marker profiles were merged into major cell types. Cell types were assigned based on canonical marker gene activity: alpha (*GCG*, *GC*, *IRX2*), beta (*INS*, *IAPP*, *MAFA*), delta (*SST*, *RBP4*, *LEPR*), PP (*PPY*, *PXK*, *SERTM1*), epsilon (*GHRL*, *VSTM2L*, *ACSL1*), activated stellate (*COL6A3*, *LUM*, *SFRP2*), quiescent stellate (*RGS5*, *FABP4*, *IL24*), endothelial (*CDH5*, *KDR*, *PLVAP*), Schwann (*SOX10*, *PLP1*, *CDH19*), lymphoid (*CD8A*, *CD8B*, *CD79A*), myeloid (*TYROBP*, *C1QB*, *TREM2*), mast (*KIT*, *TPSAB1*, *CPA3*), acinar (*REG1A*, *PRSS2*, *CTRB1*), and ductal (*CFTR*, *MMP7*, *LCN2*). To support annotation, gene-set module scores were computed using published marker panels from the Azimuth HuBMAP human pancreas reference[23] and endocrine identity gene sets[24], and cycling scores were calculated using Seurat S and G2/M gene sets[25]. UMAP[26] coordinates were computed in ArchR using addUMAP on the Harmony reduced dimensions, using dims 1 to 49, nNeighbors = 30, and minDist = 0.5. UMAP embedding was used for visualization.

### Label validation against original studies

To validate cell type annotations, we compared our final labels to the published cell type labels from four original studies for which an annotated object with cell barcodes was available. Because our annotations were at higher resolution, comparisons were performed using hierarchical concordance: for example, published “immune” labels were considered concordant with our lymphoid, myeloid, or mast labels, and published “stellate” labels were considered concordant with our activated stellate (aPSC) or quiescent stellate (qPSC) labels. Cells labeled as cycling in our annotation were excluded from correct/incorrect tallies in this validation.

### Beta cell subtypes

For unbiased identification of beta cell subtypes, we embedded only beta cells using iterative LSI in ArchR on the PeakMatrix (50,000 variable features; dims 1-50; 4 iterations), followed by Harmony[20] batch correction using sample and study as the integration variables. Based on the elbow point between the number of components and explained variance, we kept the first 8 harmonised principal components and removed any components that correlated with the number of features. Based on the remaining components, we obtained diffusion components using Rapids Single-Cell[27]. We dropped the first stationary component, based on the elbow point between the number of components and multiscale weights, and kept three diffusion components. For visualisation, we embedded these using force atlas embedding. To find archetypal cells, we used PCHA[28] (setting 4 archetypes) and assigned cells as archetypal for an archetype if they had a weight above 0.7.

For identification of Beta1 and Beta2 subtypes, we implemented a classifier similar to the original implementation[1] with minor changes. We trained the classifier on the three studies that had both type 2 diabetes and non-diabetics donors. From the training studies, we selected 2 donors randomly from each disease to set aside as a test set, in addition to all donors from all other studies and all prediabetic donors. Using the training donors, we performed feature selection, retaining only features open in at least 1% of the cells in all three studies. Like the original implementation, we performed classification using xgboost iteratively. Unlike the original implementation, we trained for 10 iterations and for each iteration, we sampled an equal number of donors from each study and disease group based on the prediction probabilities from the former iteration (starting with equal probability) and trained for 300 rounds with early stopping (using 25% of the sampled set as evaluation). All cells from all donors were evaluated using the final model and classified as either Beta1 or Beta2.

### Cell cycling pseudotime trajectories

Cell cycling pseudotime trajectories were inferred with Slingshot[29] on the Harmony-corrected low-dimensional embedding. Trajectory inference was performed in a semi-supervised manner by specifying cycling as the start cluster and fitting separate lineages ending in alpha, beta, delta, or PP. For each endpoint, Slingshot principal curves were fitted, and per-cell pseudotime values were extracted using slingPseudotime. To visualise changes in gene programmes across pseudotime, module scores were computed from the GeneScoreMatrix using the Seurat S/G2M cycling gene set and lineage-specific identity gene sets. Module scores were smoothed along pseudotime using generalised additive models with a spline term for pseudotime (basis dimension k = 6), fit by restricted maximum likelihood. The fitted trends were standardised (Z-transformed) to enable comparison across gene sets and visualised with uncertainty bands derived from the standard errors (±2 SE).

### Single-nucleus RNA-seq analysis of cell cycle trajectories

Raw FASTQ files corresponding to the transcriptomic modality of the single-nucleus multiome dataset reported by Wang et al.[1] were obtained from the European Nucleotide Archive (ENA) (BioProject: PRJNA822928). The data were aligned to the GRCh38 (hg38) genome using STARsolo (version: 2.7.10a) with GENCODE v35 annotation. Cell barcodes were matched against the Single Cell Multiome (ATAC+GEX) v1 barcode list (737k-arc-v1) with one mismatch allowed; UMIs were 12 bp, and gene expression matrices were generated using the GeneFull_Ex50pAS counting mode, counting both intronic and exonic reads. Multi-mapping reads were probabilistically assigned using the expectation-maximisation (EM) algorithm. Nuclei which were found to be high quality in the ATAC modality were used for further analysis. Cell cycle state (theta) was inferred using tricycle[30], and module scores were smoothed along theta using generalised additive models with a spline term for theta. The fitted trends were standardised (Z-transformed) to enable comparison across gene sets and visualised with uncertainty bands derived from the standard errors (±2 SE). Differential gene expression between cycling and mature cell states was performed using pyDEseq2 based on per-donor pseudobulking.

### Differential abundance analysis

Differential abundance was tested at the donor level by counting the number of cells per donor per cell type or subtype. For each test group (cell type or subtype), we fit a binomial mixed-effects model using glmmTMB[31], modelling the number of cells in that group out of the total number of cells (as defined in the text) per donor:

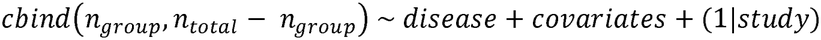

The covariates included are indicated in the text. When continuous covariates (age and BMI) were included, they were Z-transformed before modelling. Disease was encoded as ND / Pre / T2D based on harmonised metadata. Estimated marginal proportions and 95% confidence intervals were obtained using emmeans (categorical covariates) and emtrends (continuous covariates). *p* values were obtained using Wald tests on the fitted model.

### Embedding donors and nuclei using variational autoencoding

The model consists of an encoder, a decoder, a classifier and an embedding layer. The encoder is composed of two fully connected layers with 256 and 128 nodes, each followed by batch normalisation, LeakyReLU activation, and dropout (0.1). It takes unnormalised log-transformed chromatin accessibility counts with a pseudocount of 1 as input and outputs mean and log-variance vectors for the 25-dimensional latent space. The decoder mirrors the encoder architecture and takes the 25-dimensional latent space as input and outputs Poisson rate parameters for reconstruction. The embedding layer takes donor labels as input and outputs 20-dimensional embeddings, which are added to the output of the first layer in both the encoder and the decoder during training by linear projection to match the dimensions. Finally, the classifier consists of a linear layer with 32 nodes followed by batch normalisation and ReLU activation. The classifier takes the 25-dimensional latent space as input and outputs logits for cell types.

The model was trained in an unsupervised manner, that is, without the classifier, for 100 epochs using the Adam optimiser (learning rate 0.001) on mini-batches of 256 cells using the reparameterization trick to sample latent variables. The objective maximises the ELBO (Evidence Lower Bound) by combining negative log-likelihood for Poisson reconstruction with a Kullback-Leibler divergence between the latent distribution and a standard Gaussian prior. Subsequently, the model was trained for 5 epochs in a supervised manner using the same parameters but adding cross-entropy loss between cell type labels and the logits from the classifier to the objective. After training, reconstructed counts as well as latent spaces for cells and donors were obtained by encoding and decoding the data using the mean of the latent distributions, rather than the reparameterised latents.

### Donor latent space association testing

Donor embeddings learned by PeakANVI (20 dimensions; one vector per donor) were compiled into a donor-by-embedding matrix and summarised by principal component analysis (PCA) with z-score scaling. Associations between each of the first 20 donor PCs and donor covariates were tested using univariate tests selected by covariate type. For continuous covariates (Age, BMI, HbA_1c_), we fit linear models of the form PC ∼ covariate and reported the model *p* value for the covariate term. For binary covariates (Sex, ND vs T2D), we used two-sided Wilcoxon rank-sum tests on PC values between groups. For multi-level covariates (Study, Ethnicity), we used Kruskal-Wallis tests across groups; ethnicity entries labelled Unknown were excluded from ethnicity tests.

### Peak accessibility association with donor latent PCs

To link donor latent structure to chromatin accessibility, we tested for peak-level associations with the donor embedding PCs derived from PeakANVI. For each major cell type, we constructed sample-level pseudobulk peak-count matrices by aggregating snATAC-seq peak counts across cells within each donor/sample. To limit unequal sample contributions across donors, we applied cell type-specific inclusion and downsampling rules: samples with fewer than a minimum number of cells were excluded, and samples above a maximum were downsampled to the maximum (cell type-specific). Peaks were additionally filtered for each cell type to remove features with very low support across cells/samples (based on a minimum open-cell fraction per peak and exclusion of peaks absent in most samples), reducing extreme sparsity before modelling.

Peak-PC associations were tested using negative binomial generalised linear models in DESeq2[32], with likelihood-ratio testing, where each tested PC was evaluated by comparing a full model including that PC to a reduced model excluding it. In these models, we adjusted for a set of donor PCs (PC1, PC2, PC3, PC5, PC6, PC7, PC8, and PC18) that showed the strongest associations with study of origin in the donor latent space and exceeded any biological covariate association (that is, these PCs were primarily study-driven). The remaining PCs (PC4 and PC9 to PC17, PC19, and PC20) were then tested individually for peak associations after controlling for study-driven structure. Peaks with FDR < 0.05 were considered associated with the tested PC, and the association direction was determined by the sign of the corresponding PC coefficient.

### GWAS enrichment of PC-associated peak sets

GWAS enrichment analyses were performed on alpha and beta cell type peak sets associated with donor latent-space principal components (PCs). For each cell type and PC, peaks significantly associated with the PC (FDR < 0.05) were stratified by the sign of the PC coefficient (positive vs. negative), and a combined set was defined as the union of both directions. Peak coordinates (hg38) were converted to hg19 using liftOver[33]; only one-to-one-mapped intervals were retained. To standardise region definitions, peaks were converted to 1 kb windows centered on peak midpoints, and PC peak sets with less than 200 windows after liftOver were excluded.

Enrichment was evaluated using partitioned LD score regression (LDSC)[34] and TORUS[35] for eight GWAS summary statistics for type 2 diabetes [36] and HbA_1c_, glucose, IGF1, asthma, balding, left-handedness, skin pigmentation[37]. For LDSC, analyses used the 1000 Genomes European Phase 3 reference panel, were restricted to HapMap3 SNPs, and excluded the MHC region. LD scores were computed with an LD window of 1 cM, i.e., using genetic distance to define the local neighbourhood over which LD contributes to each SNP’s score. The model was conditioned on the baselineLD v2.3 annotation model and outputs were summarised using enrichment *p* values and coefficient z-scores. For TORUS, European hg19 LD blocks were used to estimate enrichment and confidence intervals for each trait and peak set. *p* values were derived from the enrichment estimate and its confidence interval using a normal-approximation approach and corrected for multiple testing using FDR.

### Activity-by-Contact enhancer-gene predictions using custom peak sets (ABC)

Enhancer-gene links were predicted per cell type using the Activity-by-Contact (ABC) framework[38] and the ABC-Enhancer-Gene-Prediction-CustomRegions workflow[39]. Candidate regulatory regions were defined by the final atlas consensus peak set, generated using the same peak definition strategy and peak-calling parameters as in the ABC pipeline, but using our atlas-derived regions as input. For each cell type, snATAC-seq fragments were pseudobulked by the final cell type labels following the ABC snATAC recommendations using the power-law distance function as the contact component. ABC scores were computed for candidate enhancer-gene pairs, and significant interactions were defined as ABC score ≥ 0.02 unless otherwise indicated.

### ChromBPNet models

ChromBPNet[40] models were trained as recommended by the original authors with few modifications. Briefly, per-cell type bigWigs of cut sites were created from cell type-resolved fragment files in ArchR, shifting the locations based on an offset calculated with compute_shift_ATAC from ChromBPNet. For training the bias model, all cell type bigWigs were concatenated. The full peak set was used for the selection of negative peaks, and for each of the five chromosome splits defined in ChromBPNet, a bias model was trained using default parameters. For each cell type, the fragment file from ArchR was used to count fragments overlapping the full peak set, and the background peaks were used to train the bias model. In each cell type, peaks with a fragment count at least one standard deviation above the average count in the background peaks were used as input for training. For each cell type and each of the five chromosome splits defined in ChromBPNet, an accessibility model is used using the bias model from the same split using default parameters.

For fine-tuning, alpha and beta cell bigWigs for cut sites were created from fragment files in ArchR, for non-diabetic and type 2 diabetic donor samples, shifting the locations based on an offset calculated with compute_shift_ATAC from ChromBPNet. Peaks linked to latent axes associated with type 2 diabetes were used as input for training. For cell type and each of the five chromosome splits defined in ChromBPNet, the scale of the corresponding bias was adjusted using adjust_bias_model_logcounts and the corresponding cell type accessibility model was fine-tuned with the adjusted bias model by training 30 epochs with a learning rate of 1e-4, with the initial convolutional layer and the convolutional stack frozen and subsequently unfreezing the convolution stack and training an additional 30 epochs with a learning rate of 1e-4.

For motif ablation, ChromBPNet models were imported in PyTorch using tangermeme[41]. Motifs were identified using FIMO and were ablated by randomly shuffling the motif 5 times. Chromatin accessibility was predicted without bias using the trained ChromBPNet models using the original and shuffled sequences. An ablation score was calculated as the absolute delta between the shuffled and the original sequence. For each motif, ablation scores were compared across the 5 training folds for non-diabetic and type 2 diabetes using a paired t-test across each peak.

## Results

### An integrated atlas of chromatin accessibility in human islets

To generate a comprehensive atlas of chromatin accessibility in human islets of Langerhans, we collected, curated, reprocessed, and integrated public single-nucleus ATAC-seq from 98 adult donors across eight studies (Fig. 1a-b, ESM Table 1 and ESM Table 2). A small majority of donors are male (n=64, 65.3%), but within each sex, there is an approximately equal proportions of non-diabetics, prediabetics, and type 2 diabetic donors (Fig. 1c), as well as similar distributions of age, BMI, and HbA_1c_ (ESM Fig. 1a). As expected, prediabetics and type 2 diabetics had progressively elevated HbA_1c_ levels compared with non-diabetics (Fig. 1d). They were also progressively older (Fig. 1e) but did not have a significantly different distribution of BMI (Fig. 1f).

**Fig. 1.**
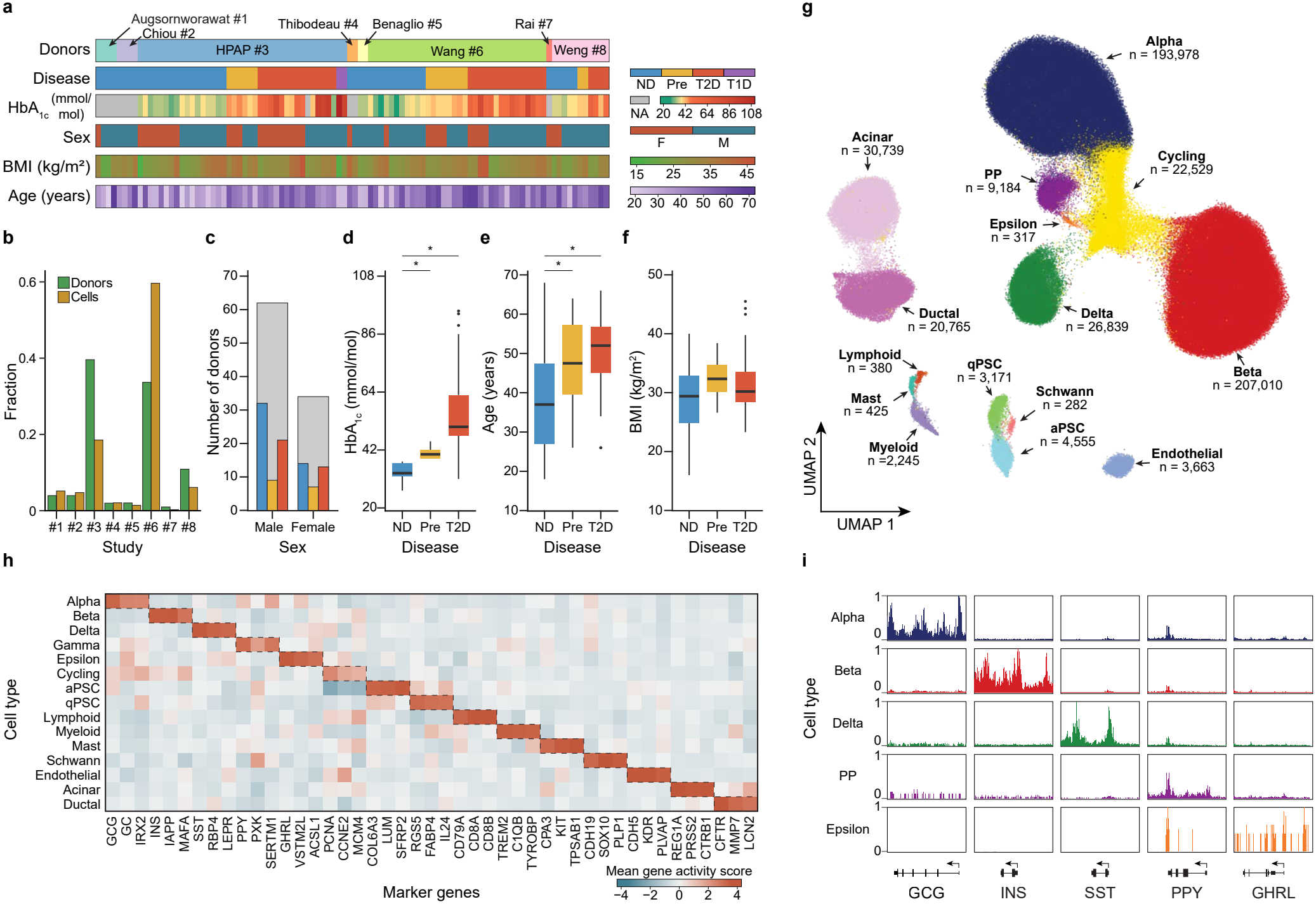
Single-nucleus chromatin accessibility atlas of human islets of Langerhans. **a)** Clinical characteristics of donors included in our atlas. Samples were obtained from eight independent studies and included adult donors classified as non-diabetic (ND), pre-diabetic (Pre), type 2 diabetic (T2D), or type 1 diabetic (T1D). Donors included both males (M) and females (F) and varied in age, haemoglobin A_1c_ (HbA_1c_) mmol/mol, and body mass index (BMI). **b)** Fraction of donors and cells stratified by study. **c)** Number of male and female donors and their contribution to each disease group (ND, Pre, and T2D). **d-f)** Distribution of HbA_1c_ mmol/mol **(d)**, age **(e)**, and BMI **(f)** across disease groups (ND, Pre, and T2D). The central line of each box indicates the median; the lower and upper bounds represent the 25th and 75th percentiles, respectively. Whiskers indicate the minimum and maximum observed values, and points denote outliers. Asterisks indicate significant differences between groups (*p* ≤ 0.05, Bonferroni-adjusted). **g)** UMAP projection of the Islet Cartography ATAC atlas coloured by cell type. n indicates the number of cells per cell type. **h)** Heatmap of average gene activity scores (row z-scored), derived from chromatin accessibility, for cell type marker genes across cell types. **i)** Pseudobulk chromatin accessibility tracks, scaled from 0 to 1, for endocrine marker genes across endocrine cell types.

After quality control of each dataset (see Methods), we obtained 526,082 high-quality nuclei, which we integrated using Harmony[20] (ESM Fig. 1b-c). Cell types were subsequently annotated using unsupervised clustering (Fig. 1g), gene activity scores and chromatin accessibility profiles surrounding marker genes (Fig. 1h-i, ESM Fig. 1d). We recovered all major cell types in human islets of Langerhans, including rare cell types such as epsilon cells and Schwann cells, as well as myeloid and lymphoid immune cells, all with similar representation across studies (ESM Fig. 1e). For the subset of studies that provided public annotations, our labels generally agree with prior assignments (ESM Fig. 1f) while providing higher resolution. For example, we resolved cells previously labelled into a broad category of immune cells into lymphoid, myeloid, and mast cell populations. Thus, our atlas provides a unified high-resolution reference of chromatin accessibility across common and rare human islet cell types.

### Cell cycle trajectories across human endocrine cells

Human endocrine cell types are generally described as long-lived cells that rarely enter the cell cycle[42, 43]. In contrast to this dogma, one of the largest clusters in our atlas is cycling cells (n=22,529 nuclei, 4.3%). This cluster contains a small central subpopulation with high gene activity scores for S-phase-specific genes (Fig. 2a), such as *TOP2A, CCNB1,* and *CDK1*. From the central subpopulation, we observed four distinct trajectories connecting to alpha, beta, delta, and PP cells (Fig. 2a, inset). These trajectories are characterised by a gradual increase of mature-like and a gradual decrease of S-phase-like chromatin accessibility and transcriptomic profiles (Fig. 2b, ESM Fig. 2a-c).

**Fig. 2.**
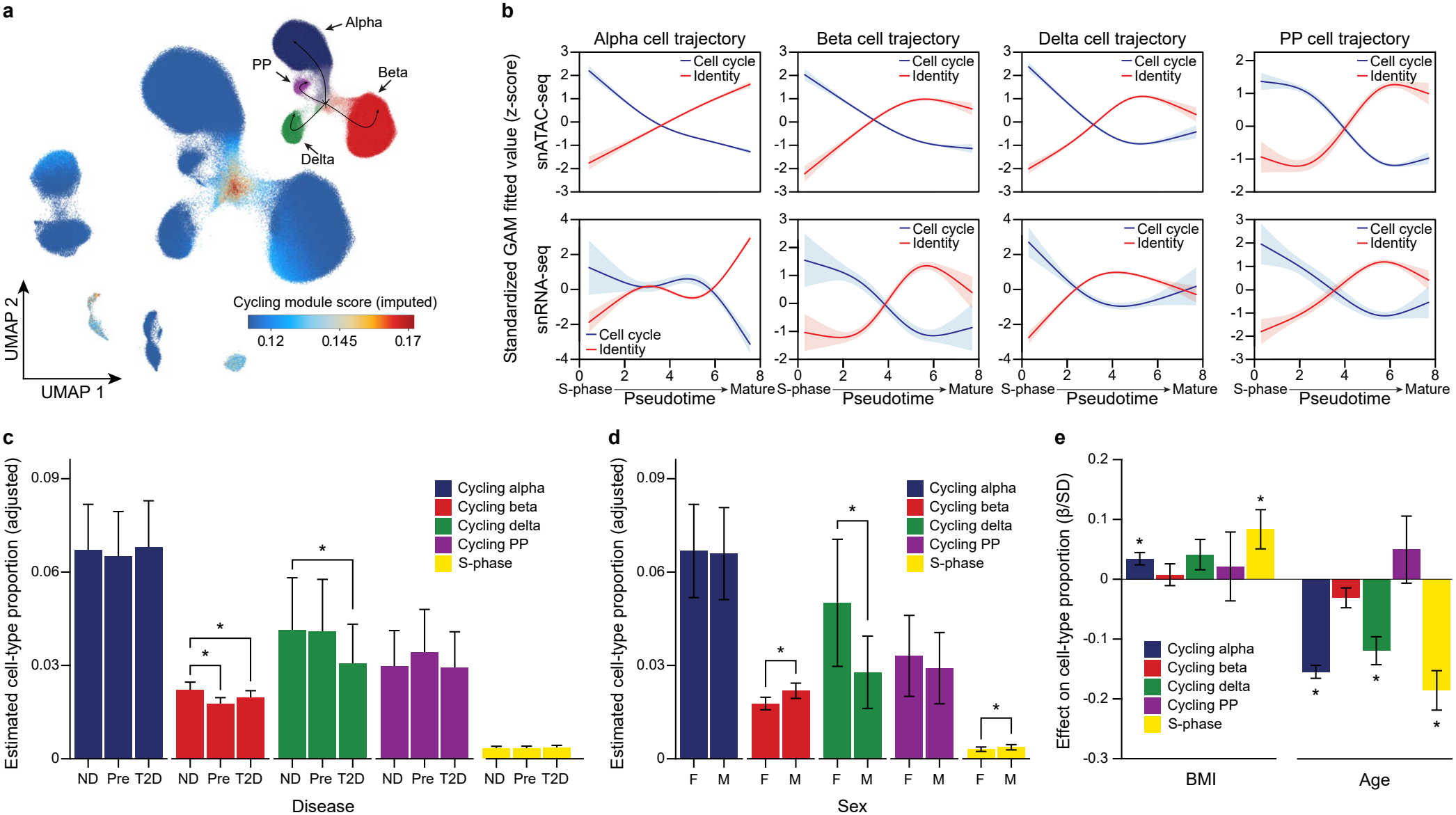
Mapping cell cycle dynamics in endocrine cells. **a)** UMAP projection coloured by imputed S/G2M (cycling) module scores, calculated from gene activity derived from chromatin accessibility. The top-right inset highlights endocrine cells, with arrows showing inferred trajectories from central cycling cells towards each endocrine cell type. **b)** Line plots of module scores along pseudotime in snATAC-seq (top) and in matched snRNA-seq (bottom). Blue lines represent S/G2M cell cycle gene set scores; red lines represent lineage-specific identity gene set scores. The y-axis shows standardised (z-scored) GAM-fitted values; shaded areas indicate ±2 standard errors (SE). **c-e)** Bar plots summarise associations between donor covariates and the proportion of cycling cells within each endocrine lineage (alpha, beta, delta, PP, and shared S-phase). For each lineage, donor-level counts of cycling versus non-cycling cells were modelled using a binomial generalised linear mixed model, with glycaemic status, age, BMI, and sex as fixed effects and study as a random intercept. For categorical covariates, disease group (non-diabetic [ND], prediabetic [Pre], type 2 diabetic [T2D]) (**c**), sex (female [F], male [M]) (**d**), bars show estimated marginal mean proportions. For continuous covariates, age and BMI (**e**), bars show the estimated model trend for the scaled covariate. Error bars represent ±SE. Asterisks indicate nominal significance for the corresponding model term (*p* < 0.05).

Obesity and type 2 diabetes have previously been linked to increases and decreases in beta cell mass, respectively[44–48]. The role of proliferation in this response remains debated, particularly given strong repression of beta cell proliferation early in life[49, 50]. We did not see an overall difference in the number of all cycling cells in islets as a function of type 2 diabetes status (ESM Fig. 2d), although several cell types show significant shifts in relative abundance, including increases in activated pancreatic stellate cells, alpha cells and Schwann cells and decreases in mast cells, beta and epsilon cells.

To further characterise endocrine cell cycle states, the cycling cells were separated into S-phase cells and cycling alpha, beta, delta, or PP cells based on their markers and position along the trajectories (ESM Table 3). These cycling endocrine cells are common, constituting 2.1 to 7.7% of the total number of endocrine cells (ESM Fig. 2e), they are similarly represented across studies (ESM Fig. 2f-g) and not enriched for putative doublets (ESM Fig. 2h), indicating that they are a reproducibly observed signal and not a result of a technical artefact in a single study.

Finally, we examined associations between cycling endocrine populations and donor traits. The relative abundance of cycling beta and delta cells is significantly decreased in type 2 diabetes (Fig. 2c), as well as associated with sex (Fig. 2d), while the relative abundance of cycling alpha cells and S-phase cells is positively associated with BMI and negatively associated with age (Fig. 2e, ESM Fig. 2i), declining from early adulthood (aged 18 to 34) through middle adulthood (aged 35 to 49) and into later adulthood (aged above 50). Together, these results reveal cell type-specific cell cycle trajectories across endocrine cell types and link endocrine cell cycling to age, BMI, sex, and diabetes status.

### Donor-level phenotypes shape cell type-specific cis-regulatory programmes

To identify salient sources of variation impacting open chromatin at the donor level, we designed and trained a semi-supervised variational autoencoder (see Methods) that learns two embeddings: one for cells and one for donors. Conceptually, the cell embedding captures cellular variation, such as cell type differences, while the donor embedding captures higher-level variation that shapes chromatin accessibility in islets of Langerhans (Fig. 3a). To evaluate the model, we reconstructed the accessibility of marker peaks and observed high concordance between predicted and observed signals (ESM Fig. 3a). Consistently, the cell latent representation separates all major and minor cell types (Fig. 3b). We next examined whether donor-level phenotypes, e.g., type 2 diabetes status, sex, BMI, and age, are encoded in the latent representations and found that they are primarily captured in the donor embedding rather than the cell embedding (Fig. 3c, ESM Fig. 3b-d). The donor-level phenotypes are often most strongly associated with different latent axes, indicating that our approach successfully disentangles the effects of otherwise correlated phenotypes. For example, components 9 and 13 separate donors with type 2 diabetes from non-diabetic donors, while components 12 and 15 separate male and female donors (Fig. 3c-e, ESM Fig. 3e). Together, these results indicate that the model captures the biological structure of the data while separating cell-level and donor-level sources of variation.

**Fig. 3.**
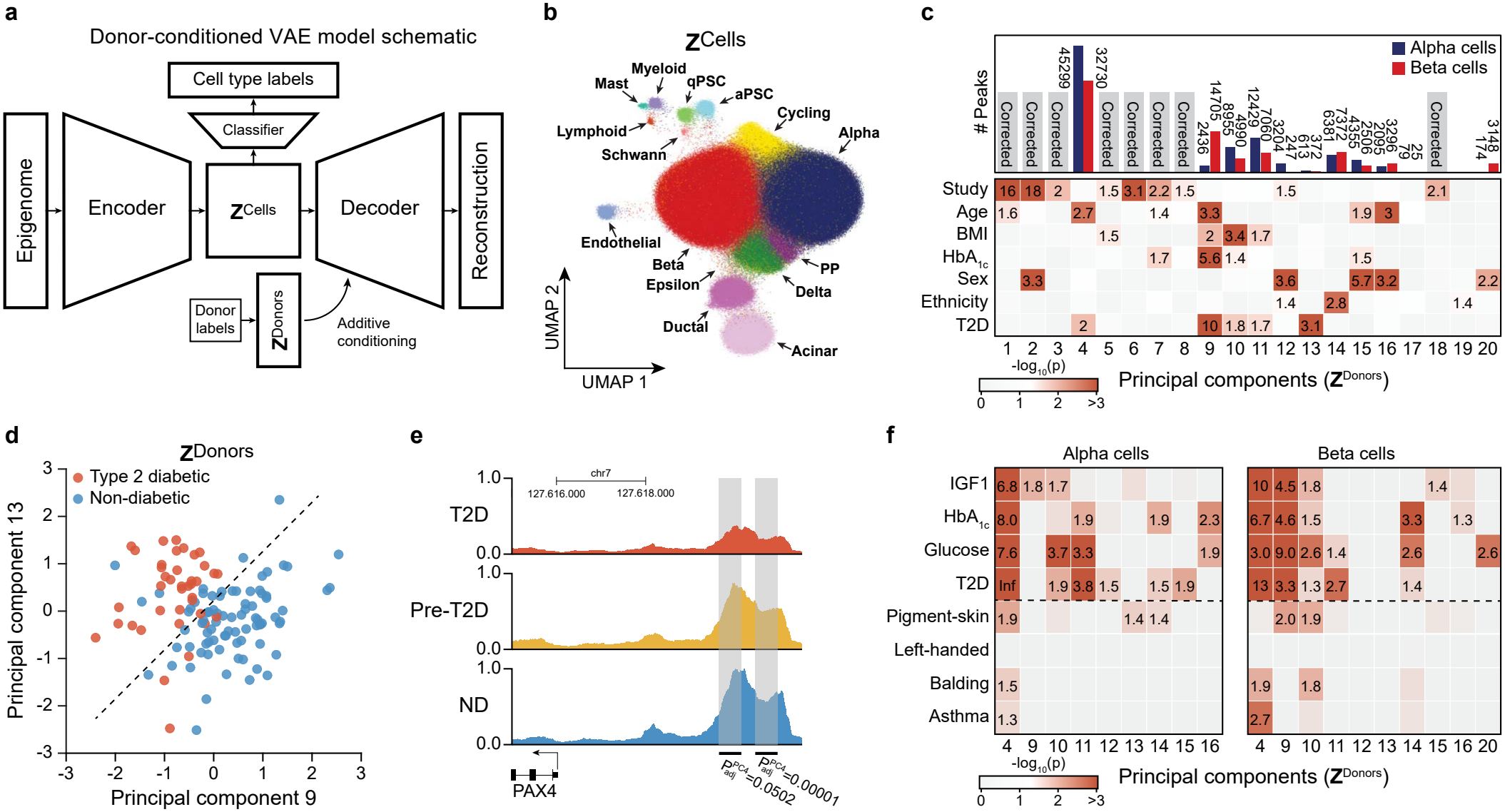
Identification of trait-associated regulatory programmes. **a)** Schematic overview of a semi-supervised variational autoencoder, which learns two embeddings: one for cells and one for donors. **b)** UMAP projection of cell latent space (Z_Cell) coloured by cell type. **c)** Top: Number of peaks significantly associated with each donor latent space (Z_Donor) principal component (PC). PCs dominated by study effects (labelled “corrected”) were used to correct for study. For other PCs, split bars indicate counts in alpha (blue) and beta (red) cells. Bottom: Heatmap of −log_10_(FDR-adjusted *p* values) for associations between PCs and donor covariates. **d)** Scatter plot of donor latent space PC9 versus PC13, which are significantly associated with disease status, coloured by disease status (red, type 2 diabetic; blue, non-diabetic). **e)** Browser tracks showing scaled chromatin accessibility (0 to 1) across the *PAX4* locus in ND, Pre-T2D, and T2D donors. Shaded regions highlight peaks correlated with donor latent space PC4 after multiple testing correction. **f)** Heatmap of −log10(FDR-adjusted *p* values) from TORUS enrichment analysis of alpha cell (left) and beta cell (right) peaks associated with donor latent PCs (FDR < 0.05, study-independent) across eight genome-wide association study (GWAS) traits.

To link donor-level phenotypes to changes in chromatin accessibility, we used linear modelling to associate per-donor per cell type pseudobulked chromatin accessibility profiles to donor-level latent axes of variation, correcting for the latent axes most strongly associated with study (ESM Table 4). For example, among the five latent axes significantly associated with type 2 diabetes status, we identified 58,976 unique peaks in alpha cells and 50,464 in beta cells (Fig. 3c). Log-odds ratios indicate minimal enrichment of peaks associated with the same latent axis across different cell types, suggesting that these peak programmes are largely cell-type-specific. In contrast, within a given cell type, peaks linked to distinct latent axes exhibit significant enrichment, indicating that donor-level phenotypes influence partially shared sets of regulatory programmes (ESM Fig. 3f). To functionally annotate these programmes, we overlapped them with chromatin state annotations from human islets of Langerhans[51] and found that the peaks overall are enriched for enhancer annotations and depleted for both promoters and CTCF sites (ESM Fig. 3g-h). To validate that the peaks are functionally important in type 2 diabetes, we leveraged public GWAS data[36, 37] and found that the peaks associated with donor-level latent axes of variation linked to diabetes status are highly enriched for diabetes- or glucose-related traits, rather than control traits (Fig. 3f, ESM Fig. 3i-j). Together, these results indicate that our approach has defined a compendium of regulatory elements functionally associated with donor-level traits across human alpha and beta cells.

### Linking trait-associated regulatory elements to target genes

Regulatory elements associated with donor-level traits can be identified at the peak level, but interpreting their biological impact requires connecting them to the genes they regulate. To address this, we used the Activity-by-Contact (ABC) model[38] (ESM Table 5) to link trait-associated peaks to candidate target genes and characterise the resulting gene programmes. We found that, on average, each peak was linked to ≈2 genes, while genes were connected to ≈4 peaks in both alpha and beta cells (Fig. 4a), consistent with connectivity estimates across 352 biosamples[52]. To evaluate the predicted peak-to-gene loops, we compared them with promoter-capture Hi-C interactions previously generated in human islets of Langerhans[51]. We found significant and increasing enrichment of experimentally validated loops with progressively stricter thresholds on ABC scores (Fig. 4b), although at the cost of fewer links being called (ESM Fig. 4a). To further assess the functional relevance of these regulatory connections, we examined gene expression levels and found that expression is associated with the number of predicted connections to the promoter (Fig. 4c), as well as with the average and sum of ABC scores (ESM Fig. 4b-c). These observations support the functional relevance of the predicted peak-to-gene links.

**Fig. 4.**
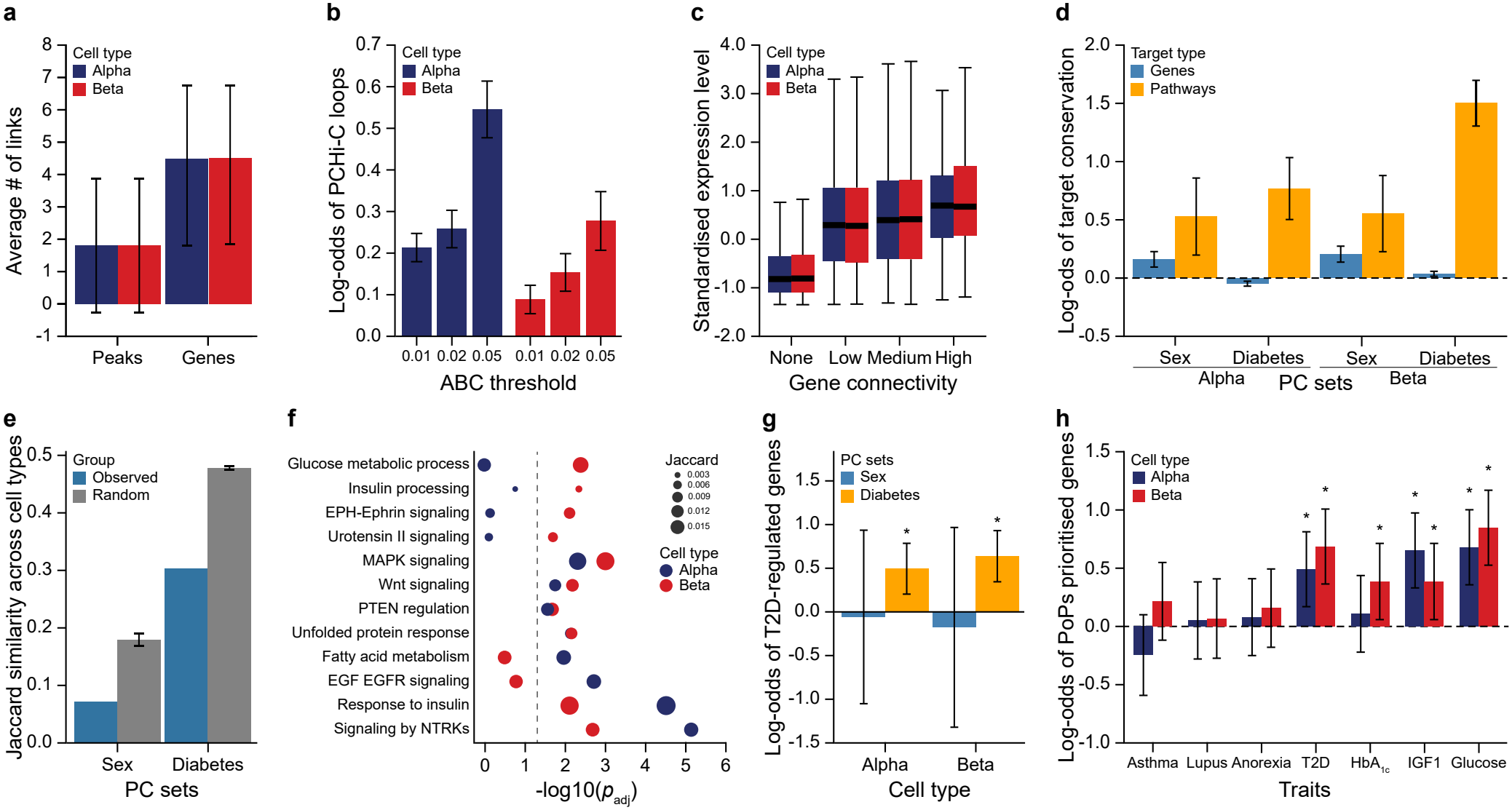
ABC-based peak-to-gene linking reveals donor PC-associated regulatory programmes in alpha and beta cells. **a**) Average number of inferred activity-by-contact (ABC) peak-to-gene links per peak and per gene in alpha and beta cells. Error bars represent ±SD. **b**) Estimated logistic regression coefficients for predicting promoter capture Hi-C (PCHi-C) interactions using ABC calls (at the indicated thresholds) while controlling for genomic distance. Error bars represent the 95% confidence interval. **c**) Standardised expression of linked target genes stratified by gene connectivity, grouped by the number of promoter-linked regulatory elements in alpha and beta cells. Boxes represent the interquartile range with the median, and whiskers extend to 1.5 × IQR. **d**) Log-odds enrichment of overlap among donor PC-associated target sets in alpha and beta cells, shown separately at the gene and pathway levels for sex- and diabetes-related PC sets. Error bars represent 95% confidence interval. **e**) Jaccard similarity of donor PC-associated target gene sets between alpha and beta cells for sex- and diabetes-related PC sets, compared with random gene sets matched for the percentage of peaks shared between cell types. Error bars represent ±SD. **f**) Pathway enrichment of diabetes-associated target genes in alpha and beta cells. Points denote enriched pathways, the x-axis shows −log10(adjusted *p* values), and point size indicates Jaccard overlap. **g**) Log-odds enrichment of diabetes-associated target genes among genes differentially expressed between type 2 diabetic and non-diabetic donors, shown for sex- and diabetes-related PC sets in alpha and beta cells. Error bars represent the 95% confidence interval. Asterisks indicate *p* < 0.05. **h**) Log-odds enrichment of Polygenic Priority Score (PoPS)-prioritised genes among diabetes-associated target genes for the indicated GWAS traits in alpha and beta cells. Error bars represent the 95% confidence interval. Asterisks indicate *p* < 0.05.

We next compared the gene sets connected to peaks correlated with latent axes associated with type 2 diabetes and sex. We found low enrichment of gene sets across latent axes associated with the same trait, but pathway enrichment analysis revealed strong convergence on shared biological processes (Fig. 4d). Thus, distinct regulatory programmes associated with different latent axes tend to regulate different genes that participate in common pathways. Comparisons across cell types revealed less overlap than expected by chance of peak-to-gene links between alpha and beta cells (Fig. 4e). Consistently, many pathways associated with diabetes-linked peaks were cell type-specific. For example, beta cell programmes were enriched for glucose metabolism and insulin processing, whereas alpha cell programmes showed enrichment for fatty acid metabolism and responses to insulin (Fig. 4f, ESM Table 6). Because this approach associates genes with traits indirectly through regulatory elements, we sought independent support using gene expression data. Genes predicted to be associated with type 2 diabetes through our approach were significantly enriched among genes differentially expressed between type 2 diabetic and non-diabetic donors, but not among genes differentially expressed between sexes (Fig. 4g). Conversely, genes predicted to be associated with sex were enriched among sex-differentially expressed genes (ESM Fig. 4d). Finally, we also compared the predicted gene sets to gene sets prioritised from GWAS using PoPS[53] and found that the genes predicted to be associated with type 2 diabetes are significantly enriched for genes prioritised in diabetes or glucose-related traits, but not for control traits (Fig. 4h). Together, these results indicate that we have defined a map enriched for functionally relevant trait-associated regulatory connections in human alpha and beta cells.

### PBX1 as a putative regulator of human beta cell programmes

As a proof-of-concept for using our atlas to guide new discoveries, we developed a three-layered strategy to nominate putative transcriptional regulators of peaks linked to latent axes associated with type 2 diabetes in alpha and beta cells. First, we performed motif enrichment analyses in peaks positively and negatively associated with donor-level latent axes linked to type 2 diabetes. Second, we trained ChromBPNet[40] models on per-cell type pseudobulk accessibility profiles, fine-tuned them on non-diabetic or type 2 diabetic donors (ESM Fig. 5a). After confirming that the models accurately reconstruct both counts and profiles (ESM Fig. 5b-d), we performed motif ablation to estimate the importance of motifs. Third, we investigated gene expression levels of transcription factors associated with motif clusters in alpha and beta cells from non-diabetics, prediabetics, and type 2 diabetics. Across those three analyses, we recovered known regulators of beta cell function, including HNF1A (Fig. 5a), which has previously been implicated in type 2 diabetes pathogenesis[54–56]. Among several hits, we also identified PBX1 as a candidate regulator of beta cells, as PBX1 motifs are enriched in peaks correlated with latent axes associated with type 2 diabetes. Further, motif ablation of the PBX1 motif specifically showed high motif importance in diabetic samples, suggesting that PBX1 activity is preferentially associated with the diabetic regulatory state, and finally, PBX1 expression is modestly increased in prediabetic donors and strongly elevated in type 2 diabetic donors (Fig. 5a). To further evaluate the role of PBX1, we inferred PBX1-regulated peaks using motif matches and ablation scores and observed strong enrichment of type 2 diabetes GWAS variants within these regions (Fig. 5b). Genes linked to predicted PBX1-regulated peaks are also significantly enriched among genes differentially expressed between diabetic and non-diabetic beta cells (Fig. 5c) and more strongly than the other identified candidate regulators (ESM Fig. 5e). To evaluate whether PBX1 is uniformly dysregulated across beta cells in type 2 diabetes or not, we performed subtype analysis. We identified four beta cell states. These states did not form distinct clusters but exist on a continuum. To characterise each state, we identified and compared archetypal cells associated with each state (Fig. 5d, ESM Fig. 5f). We compared the archetypal cells by differential gene expression analysis followed by gene set enrichment analysis and found divergent transcriptomic signatures; archetype 1 is enriched for neuronal-like pathways and cAMP-regulating phosphodiesterases, archetype 2 is enriched for protein processing pathways and unfolded protein response, archetype 3 represents beta cells enriched for lipid metabolism and archetype 4 represents canonical beta cell genes and carbohydrate sensing (ESM Fig. 5g). Based on snATAC-seq, two subtypes have previously been identified by the Sander group[1]. To test if these subtypes could also be detected in our atlas, we implemented a classifier to predict Beta1 and Beta2 states, and found that, across studies, we could recapitulate the original finding that non-diabetics are enriched for Beta1 cells, while type 2 diabetics are enriched for Beta2 cells, and prediabetics are in between (Fig. 5e). Interestingly, we found that archetype 1 is strongly enriched for Beta2, while archetype 3 is strongly enriched for Beta1 (Fig. 5f), providing evidence that Beta1 and Beta2 can be found in an unsupervised manner. PBX1 expression is significantly higher in archetype 1 and lower in archetype 2 compared to all other archetypes (Fig. 5g), supporting that PBX1 may play a role in the adaptation towards the type 2 diabetes-associated Beta2 state. Finally, analysis of independent proteomic data[57, 58] showed increased PBX1 protein abundance in type 2 diabetes (Fig. 5h), with levels positively associated with HbA_1c_ and negatively associated with both baseline and glucose-stimulated insulin secretion (Fig. 5i-k). Together, these results nominate PBX1 as a potential regulator of beta cell dysfunction in type 2 diabetes and illustrate how the atlas can be used to identify disease-relevant regulatory factors.

**Fig. 5.**
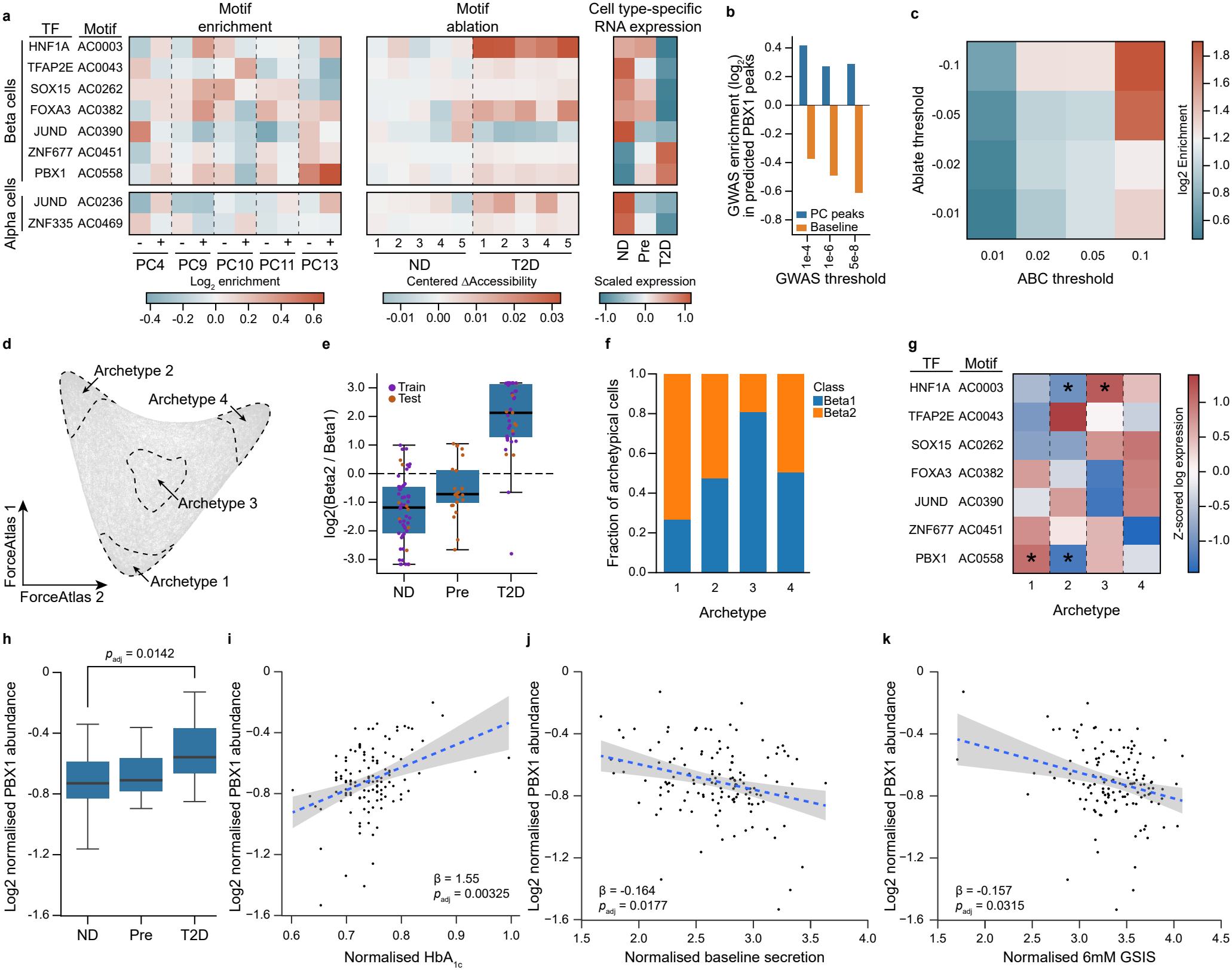
Nominating PBX1 as a candidate regulator of diabetic beta cell programmes. **a**) Cell type-specific heatmap of transcription factors linked to donor latent PCs associated with type 2 diabetes. Left: motif enrichment at peaks positively or negatively associated with diabetes-linked latent PCs in beta and alpha cells; the colour indicates log_2_ enrichment. Middle: motif ablation scores from ChromBPNet models fine-tuned on non-diabetic (ND) or type 2 diabetic (T2D) samples shown for five folds; colour indicates the centred predicted change in accessibility. Right: cell type-specific RNA expression of candidate transcription factors across ND, prediabetic (Pre), and T2D donors; colour indicates scaled RNA expression. **b**) Log_2_ enrichment of type 2 diabetes GWAS variants in predicted PBX1-regulated beta cell peaks at increasing GWAS significance thresholds, compared with baseline peaks. **c**) Log_2_ enrichment of genes linked to predicted PBX1-regulated beta cell peaks among genes differentially expressed between diabetic and non-diabetic beta cells across ABC and ablation score thresholds. Colours indicate log2 enrichment. **d)** ForceAtlas embedding of beta cells. The dotted outlines indicate the location of archetypal cells (archetype weight ≥ 0.7). **e)** Box plot showing the log2 ratio between Beta2 and Beta1 subtypes in ND, Pre and T2D donors. Boxes indicate the median and interquartile range; whiskers extend to 1.5 × IQR. The dots indicate individual donors, and the colours indicate whether they were used for training or testing. **f)** Stacked bar plot showing the fraction of Beta1 and Beta2 among the archetypal cells for each of the indicated archetypes. **g)** Heatmap showing the z-scored normalised log expression of the indicated transcription factors in the archetypal cells for each of the indicated archetypes. Asterisks indicate FDR ≤ 0.05 differences in an archetype compared with all other archetypes. **h)** PBX1 protein abundance in ND, Pre, and T2D donors in an independent proteomic dataset. Boxes indicate the median and interquartile range; whiskers show the distribution within the plotting range. Adjusted *p* values are indicated above comparisons. **i-k**) Association between normalised PBX1 protein abundance and normalised HbA_1c_ (i), normalised baseline insulin secretion (j), and normalised 6 mM glucose-stimulated insulin secretion (GSIS) (k). Dashed lines show linear fits, shaded areas denote 95% confidence intervals, and the regression coefficient and adjusted *p* value are shown in each panel.

## Discussion

In this study, we created a unified reference atlas of chromatin accessibility in human islets of Langerhans by integrating snATAC-seq data from 98 donors across eight studies to provide a comprehensive map of regulatory landscapes across common and rare islet cell types. Previous single-nucleus chromatin accessibility studies of islets have been limited by modest sample sizes and technical heterogeneity, which constrains the detection of reproducible regulatory signals across individuals. By harmonising and integrating data across studies, we increase statistical power and enable the systematic identification of regulatory variation associated with physiological and pathological traits. We leveraged this to reveal that cycling endocrine cells are more abundant than expected, and that their abundance is linked to age, BMI, sex, and type 2 diabetes, indicating that cell cycle dynamics may play a broader role in islet biology than traditionally recognised. However, it remains to be demonstrated whether the cells complete the cell cycle, or if the cells enter a primed or non-productive state without completing the cell cycle. To illustrate the atlas’s potential for discovery, we integrated motif enrichment, predictive modelling of chromatin accessibility, and expression data to nominate PBX1 as a putative regulator of beta cell programmes linked to type 2 diabetes. PBX1 forms heterodimers with PDX1[59], a master regulator of beta cell function. Furthermore, PBX1 has previously been reported to be required for normal pancreatic function and development in mice[60] and overexpression of PBX1 to improve glucose tolerance in diabetic mice[61]. Collectively, these results indicate that PBX1 is a strong candidate gene for regulating beta cell programmes in type 2 diabetes. To enable the use of our atlas, we created the Islet Cartography portal (https://www.isletcartography.com/), where the data can be browsed by cell type, sex, BMI, age and diabetes status, thereby enabling contextualization of, for example, genetic variants. Thus, our atlas is publicly available as a resource for the community, and the proof-of-concept highlights the power of the atlas to accelerate future studies into type 2 diabetes by prioritising candidate regulators.

We applied a semi-supervised variational autoencoder to jointly model cell- and donor-level variation. Donor-level variation is often treated as a confounding factor in single-cell analyses, but our results highlight its biological relevance, as our donor embedding captures axes of variation associated with traits such as type 2 diabetes, sex, age, and BMI. These programmes of regulatory elements associated with these donor-level axes of variation appear to be largely cell type-specific and are predominantly linked to active enhancers, typically involving distinct sets of regulatory elements and genes. Despite this apparent diversity, programmes associated with the same trait converge on shared biological pathways. This convergence suggests that islet cells may integrate diverse regulatory inputs associated with complex traits through distinct, cell type-specific mechanisms that ultimately act on common biological processes. In this context, the regulatory element programmes identified here may reflect a chromatin accessibility blueprint of how donor-level traits affect gene regulation.

Donor-level variation reflects a composite of genetic, environmental, and technical influences. Our ability to disentangle these influences depends on their representation in the atlas and effect size. Thus, diverse representation is critical for resolving the sources of inter-individual variation and increasing depth in each sample is necessary for accurately modelling rare cell types. Our atlas is limited by the diversity of the underlying datasets in terms of donor characteristics and experimental methods. In the future, we envision enriching our atlas with additional deeply characterised datasets from large and diverse cohorts with rich phenotypic annotations, as well as with multi-modal datasets and experimental perturbations. Collectively, this will unlock deeper mechanistic insight into inter-individual variation in both common and rare islet cell types.

Overall, our atlas provides a central and unified platform for the community to explore human islet regulatory programmes at unprecedented resolution, linking chromatin accessibility to donor traits and cell type-specific biology, thereby paving the way towards deeper insight into human islet cells in health and disease.

## Supporting information

ESM Figures

ESM Tables

## Authors and Affiliations

Functional Genomics and Metabolism Research Unit, Department of Biochemistry and Molecular Biology, University of Southern Denmark, Odense, Denmark Jonas Lemvig, Isabell Victoria Strandby Ernst & Jesper G. S. Madsen

## Acknowledgements

All the computations were performed on the UCloud interactive HPC system, which is managed by the eScience Center at the University of Southern Denmark. This manuscript used data from the FUSION tissue dataset (phs001188.v3.p1) contributed by the NHGRI intramural project ZIAHG000024 and data acquired from the database (https://hpap.pmacs.upenn.edu/) of the Human Pancreas Analysis Program (HPAP; RRID:SCR_016202). HPAP is part of a Human Islet Research Network (RRID: SCR_014393) consortium (UC4-DK112217, U01-DK123594, UC4-DK112232, and U01-DK123716). This manuscript also includes analyses from HumanIslets.com funded by the Canadian Institutes of Health Research, JDRF Canada, and Diabetes Canada (5-SRA-2021-1149-S-B/TG 179092) with data from islets isolated by the Alberta Diabetes Institute IsletCore with the support of the Human Organ Procurement and Exchange program, Trillium Gift of Life Network, BC Transplant, Quebec Transplant, and other Canadian organ procurement organisations with written informed donor consent as approved by the Human Research Ethics Board at the University of Alberta (Pro00013094). Finally, the authors acknowledge the members of the MadLab group for scientific discussions that improved the quality of this manuscript. During the preparation of the manuscript, an AI language model was used to assist with language editing, including grammar, phrasing, and clarity. All intellectual content, analysis, interpretations, and conclusions were developed and verified by the authors, who take full responsibility for the final content of this manuscript.

## Data availability

All datasets included in the atlas are publicly available (either openly or through managed access) and summarised in the methods, datasets section. The integrated atlas is available for browsing at www.isletcartography.com and downloadable at zenodo.org/records/23729945. Code is available on GitHub at https://github.com/madsen-lab/IsletATAC_Atlas

## Funding

This work was supported by the Novo Nordisk Foundation (NNF21OC0068929).

## Ethics statement

Ethics permission was not required for this study.

## Authors’ relationship and activites

The authors declare no competing interests.

## Contribution statement

J.G.S.M. conceptualised the project. J.L. and J.G.S.M. implemented the code, performed analysis, and prepared figures with contributions from I.V.S.E. J.G.S.M. supervised the work. J.L. and J.G.S.M. wrote and edited the manuscript with inputs from I.V.S.E. J.L. and J.G.S.M. are responsible for the integrity of the work as a whole. All authors approved the final version.

## Notes

https://www.isletcartography.com/

### Competing Interest Statement

The authors have declared no competing interest.

