## Supplementary material for "Charting single-nucleus chromatin accessibility in human pancreatic islets": ESM Figures

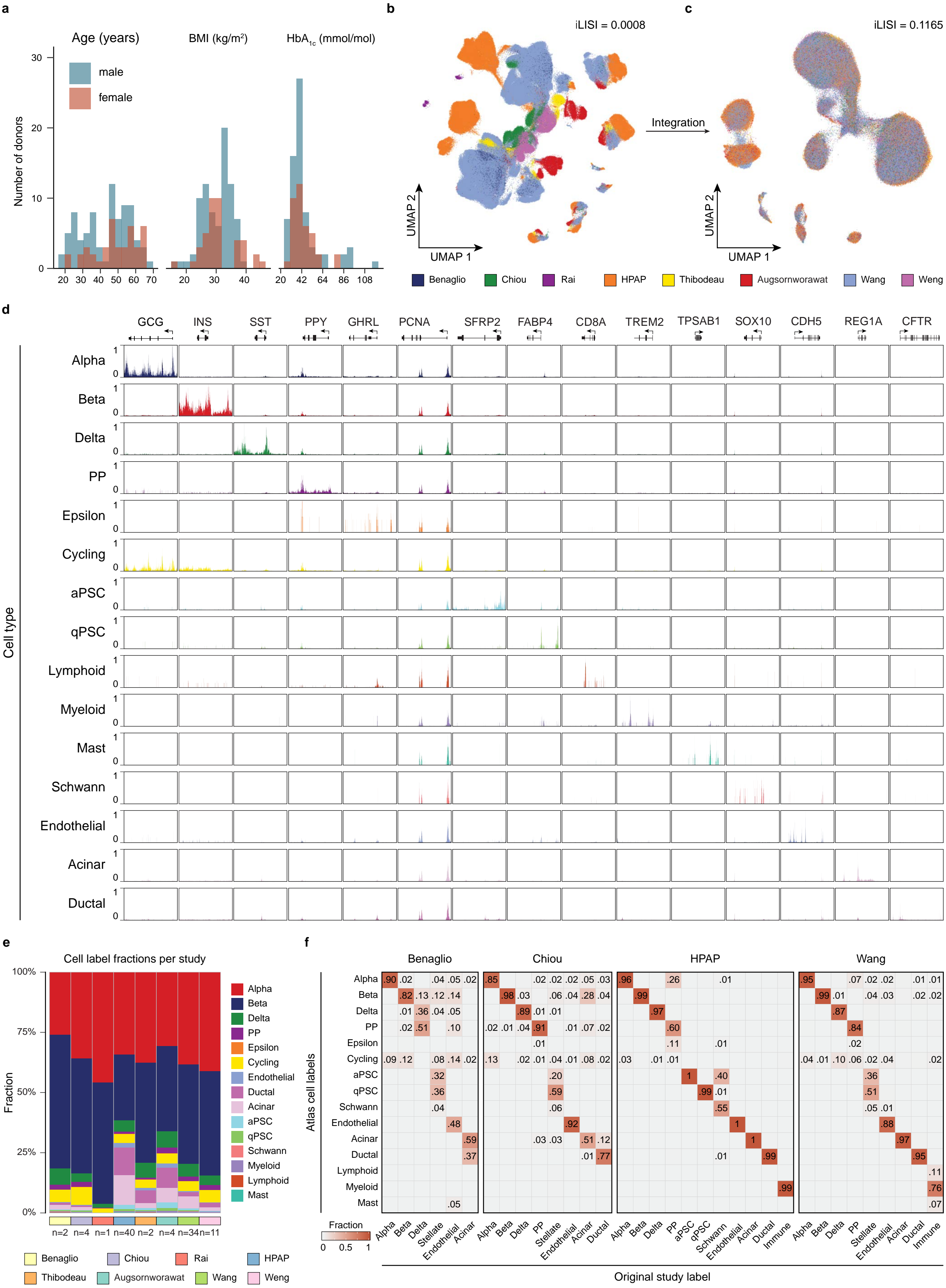



### Electronic supplementary material Figure 1. Related to Figure 1.

**a)** Histogram of donor age, BMI, and $HbA_{1c}$ percentage, stratified by sex. **b-c)** UMAP projection coloured by study before integration, using iterative Latent Semantic Indexing (LSI) for dimensionality reduction **(b)**, and after Harmony integration **(c)**. The median integration local Inverse Simpson's Index (iLISI), shown in the top-right corner, measures integration quality. **d)** Pseudo-bulk chromatin accessibility tracks, scaled from 0 to 1, for marker genes across cell types. **e)** Stacked bar plot of the fraction of cells in each cell type per study, with the number of donors indicated below the x-axis**. f)** Heatmap coloured by the fraction of agreement between atlas annotations and original study annotations, for the studies that provided them.

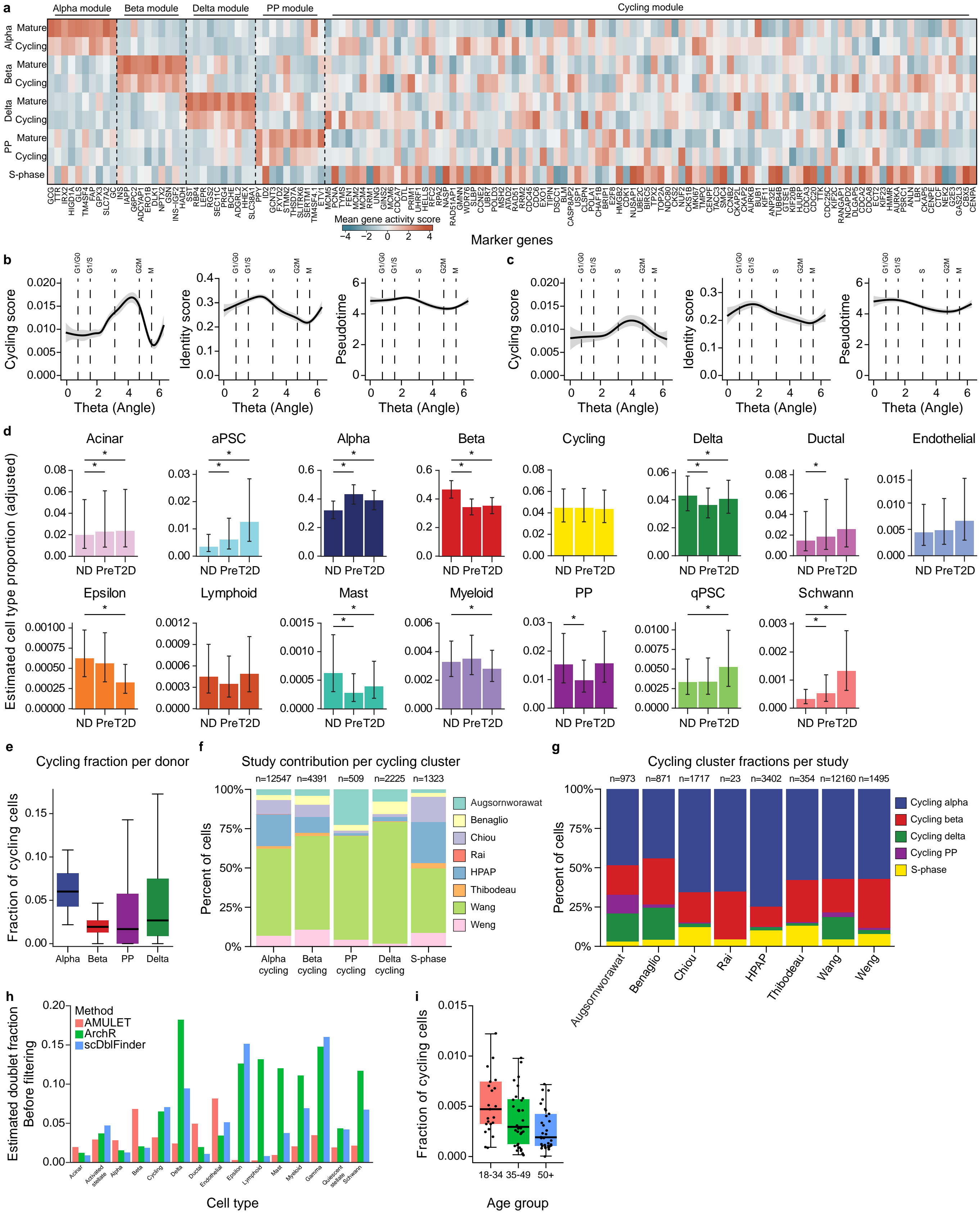


### Electronic supplementary material Figure 2. Related to Figure 2.

**a)** Heatmap showing average gene activity scores (row z-scored), derived from chromatin accessibility, for endocrine cell type and S/G2M (cycling) marker genes across cycling clusters. **b-c)** Line plots of GAM-smoothed cell cycle score, identity score, and pseudotime as a function of cell cycle position (theta) inferred with tricycle for alpha cells **(b)** and beta cells **(c)**. **d)** Bar plots of the estimated proportion of each cell type among all cells per donor, across disease groups (ND, Pre, and T2D). Proportions were modelled using a binomial generalised linear mixed model (GLMM) with disease group, age, and sex as fixed effects and study as random intercept. Error bars represent 95% confidence intervals, and asterisks indicate statistically significant differences ($p < 0.05$) compared with the reference group (ND). Each plot corresponds to a distinct cell type. **e)** Box plot showing the fraction of cycling cells in each major endocrine cell type. The central line of each box indicates the median; the lower and upper bounds represent the 25th and 75th percentiles, respectively. Whiskers indicate the minimum and maximum observed values. **f)** Stacked bar plot showing the fraction of cells from each study within each cycling cluster (alpha, beta, delta, PP, and shared S-phase). The number of cells in each cluster is indicated above each bar. **g)** Stacked bar plot showing the fraction of cells from each cycling cluster (alpha, beta, delta, PP, and shared S-phase) within each study. The number of cycling cells in each study is indicated above each bar. **h)** Bar plot showing the fraction of nuclei identified as doublets for each cell type, per doublet detection method (AMULET, ArchR, and scDblFinder). **i)** Box plot showing the fraction of cycling cells by age group (18-34, 35-49, and 50+ years). The central line of each box indicates the median; the lower and upper bounds represent the 25th and 75th percentiles, respectively. Whiskers indicate the minimum and maximum observed values. Each dot represents a single donor.

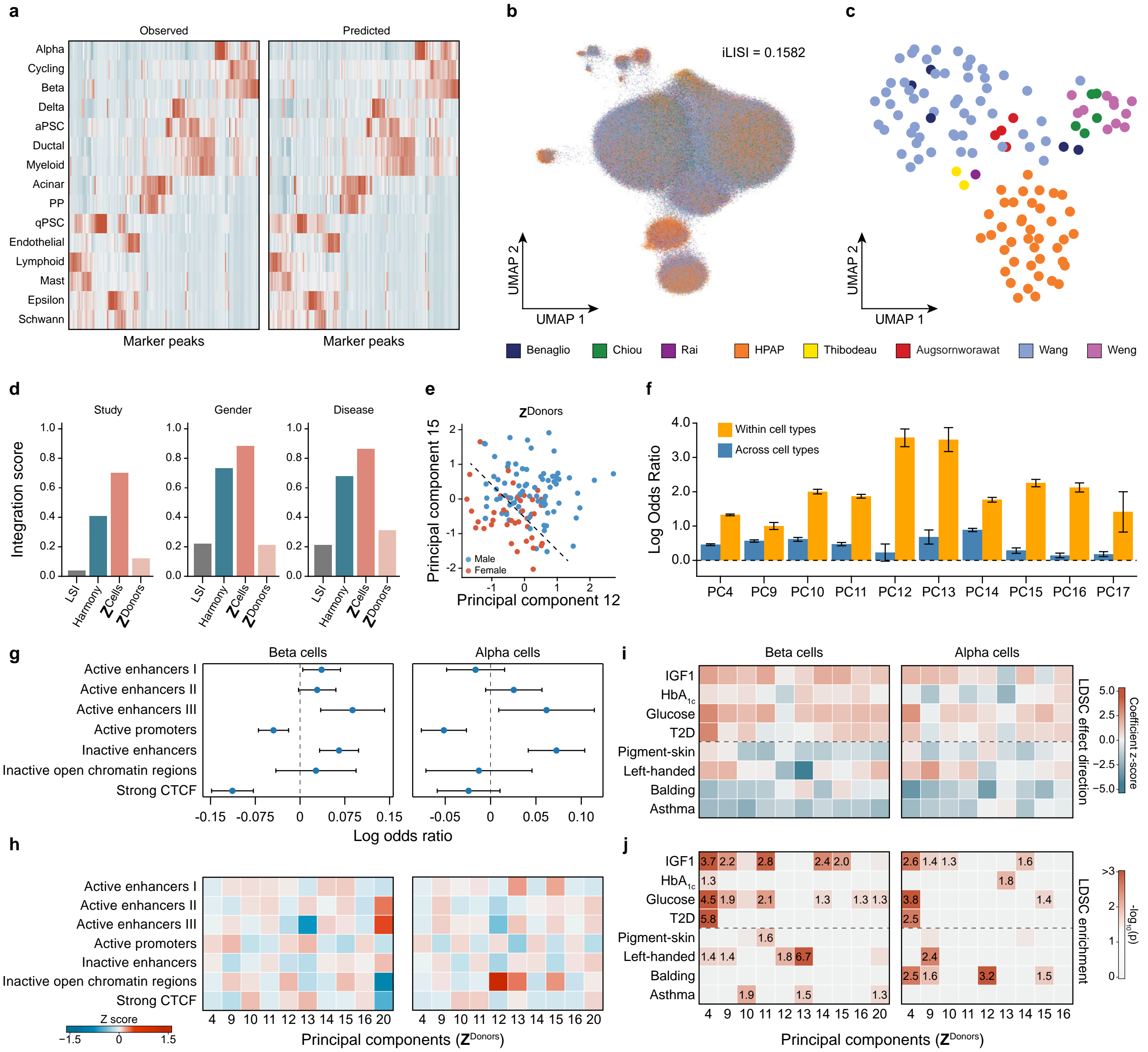


### Electronic supplementary material Figure 3. Related to Figure 3.

**a)** Heatmaps of average gene activity scores (row z-scored), derived from chromatin accessibility, for cell type marker genes across cell types (left: observed; right: predicted from the semi-supervised variational autoencoder). **b)** UMAP projection of the cell latent space (Z_Cell) coloured by study. The iLISI score summarises study mixing in the cell latent space. **c)** UMAP projection of the donor latent space (Z_Donor) coloured by study. Each point represents one donor. **d)** Integration scores (median scaled iLISI) for study, sex, and disease in LSI space, Harmony space, the cell latent space (Z_Cell), and the donor latent space (Z_Donor). **e)** Scatter plot of donor latent space PC12 versus PC15, coloured by sex. **f)** Overlap of peak sets associated with the indicated donor PCs within cell types and across cell types, shown as log odds ratios. Error bars represent the 95% confidence interval. **g)** Enrichment of chromatin state annota-tions in all PC-associated peaks in beta and alpha cells. Points denote enrichment esti-mates, and horizontal bars denote the 95% confidence interval. **h)** Enrichment of chromatin state annotations in PC-associated peak sets in beta and alpha cells. The colour indicates the scaled z-score. **i-j)** Z-scores of signed stratified linkage disequilibrium (LD) score regression coefficients **(i)** and trait enrichment displayed as $-\log10(p)$ **(j)** for donor PC-associated peak sets across diabetes, glycaemic, and control GWAS traits in beta and alpha cells.

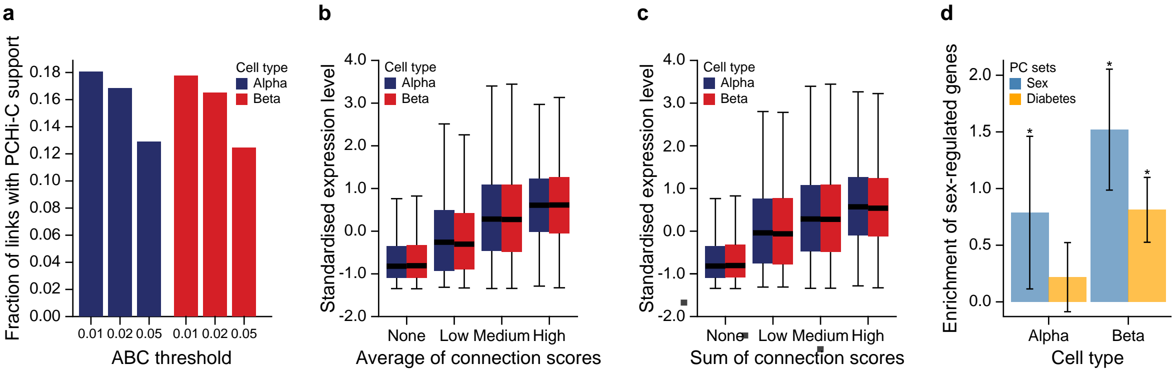


### Electronic supplementary material Figure 4. Related to Figure 4.

**a)** Fraction of predicted peak-to-gene links supported by human islet promoter capture Hi-C (PCHi-C) interactions at the indicated activity-by-contact (ABC) score thresholds. **b-c)** Standardised expression of linked target genes stratified by the average **(b)** and by the summed **(c)** ABC score of promoter-linked regulatory elements in alpha and beta cells. Boxes represent the interquartile range with the median, and whiskers extend to 1.5 **×** IQR. **d)** Log-odds enrichment of genes differentially expressed between sexes among donor PC-associated target genes in alpha and beta cells, shown for sex- and diabetes-related PC sets. Error bars represent the 95% confidence interval.

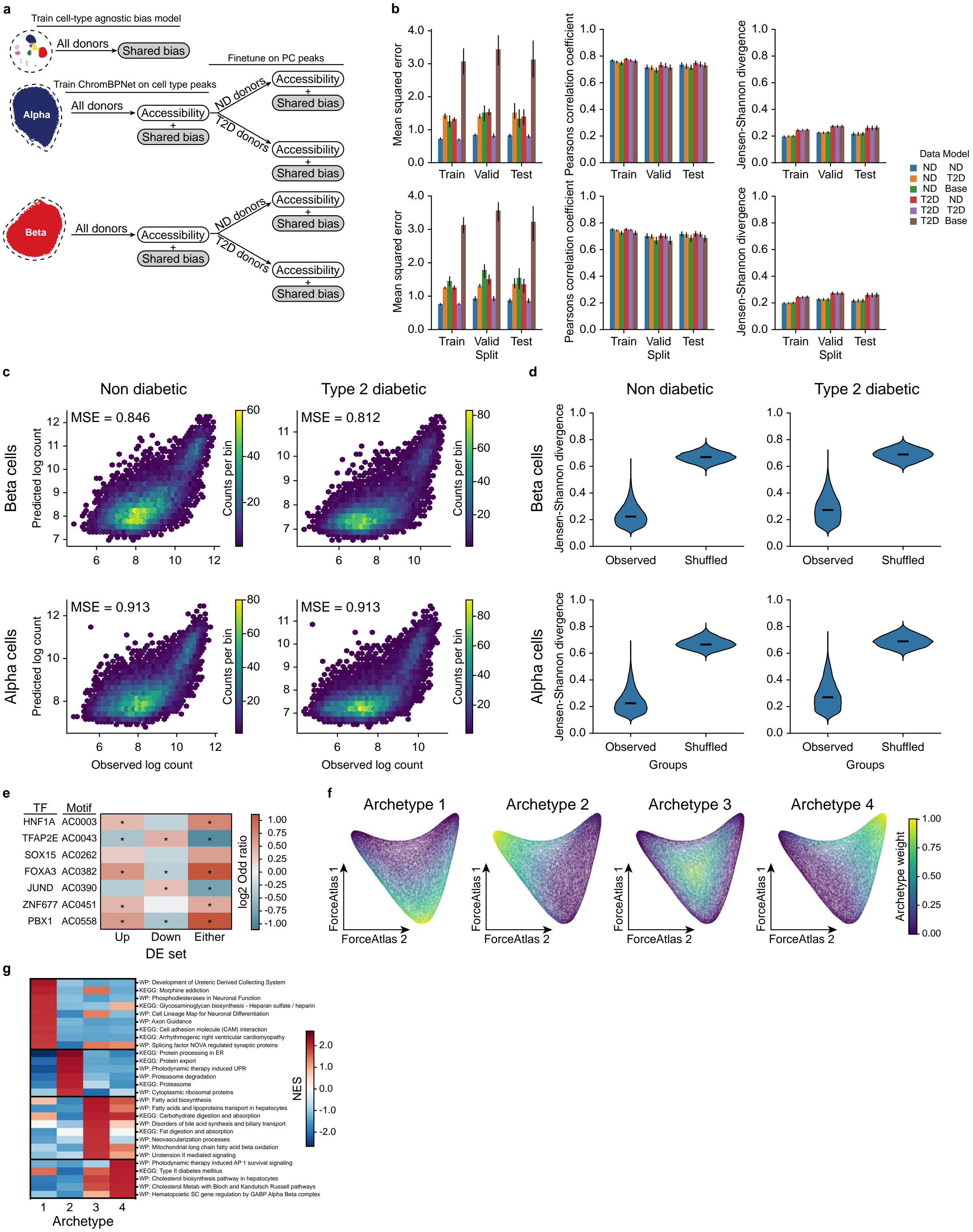


### Electronic supplementary material Figure 5. Related to Figure 5.

**a)** Schematic of the ChromBPNet workflow. A cell type-agnostic bias model was first trained across all donors. Cell type-specific accessibility models were then trained on alpha- or beta-cell peaks from all donors and fine-tuned on donor PC-associated peaks from non-diabetic (ND) or type 2 diabetic (T2D) donors. **b)** Performance of beta-cell (top) and alpha-cell (bottom) ChromBPNet models across training, validation, and test splits. Bars show mean squared error, Pearson correlation coefficient, and Jensen–Shannon divergence for models trained on all donors and after fine-tuning on ND or T2D donors. Error bars represent ±SD across training folds. **c)** Comparison of observed and predicted log counts for beta-cell (top) and alpha-cell (bottom) models after fine-tuning on ND or T2D donor data. Each hexbin shows the density of peaks by observed and predicted accessibility, and mean squared error is shown in each panel. **d)** Jensen–Shannon divergence between observed and predicted accessibility profiles for beta-cell (top) and alpha-cell (bottom) models in ND and T2D donors, compared with shuffled controls. Violin plots show the distribution across samples, with central lines marking the median. **e)** Heatmap showing log2 odds ratios for predicted target genes of each motif among genes upregulated, downregulated, or either up- or downregulated in beta cells in type 2 diabetes. Predicted target genes were defined as genes linked (ABC $\geq 0.02$) to predicted binding sites (ablation score $\leq -0.01$). **f)** ForceAtlas embeddings of beta cells showing the weights for archetypes 1 to 4. **g)** Heatmap showing the normalised enrichment score (NES) from gene set enrichment analysis per archetype, using gene sets from WikiPathways (WP) or the Kyoto Encyclopedia of Genes and Genomes (KEGG). For each archetype, archetypical cells were defined (archetype weight $\geq 0.7$) and compared with archetypical cells from all other archetypes. Differential expression analysis was performed using pseudo-bulk profiles, and genes were ranked by the test statistic.
